# Characterization of R loops and long-range chromatin loops at the *FXN* locus in an induced pluripotent stem cell model of Friedreich’s Ataxia

**DOI:** 10.64898/2026.12.23.776486

**Authors:** Thomas Malachowski, Ravi Boya, Jill. S. Napierala, Marek Napierala, Jennifer E. Phillips-Cremins

## Abstract

Dysregulation of RNA:DNA hybrids is associated with multiple repeat expansion disorders and is postulated to play a role in molecular pathophysiology in disease. Friedreich’s ataxia (FRDA) is an inherited, autosomal recessive disease caused by the unstable expansion of a GAA short tandem repeat (STR) tract in the first intron of the *FXN* gene. Previous studies have identified R-loop, STR tract length, chromatin, and gene expression changes in FRDA. However, emerging evidence suggests additional inquiry into the relationship between R-loops and the mutation-length GAA STR tract is needed. Using human induced pluripotent stem cell (iPSC) lines with normal-length and mutation-length GAA STR tracts, we investigated R-loop signal, mRNA levels, and higher-order chromatin folding both at the *FXN* locus and genome-wide. Using R-loop CUT&Tag, we identified thousands of R-loop peaks genome-wide and confirmed the known correlation between mRNA levels and R-loop signal at promoters. At the *FXN* promoter, however, we observed strong R-loop signal in both normal-length and mutation-length iPSC lines despite high versus low levels of *FXN* mRNA, respectively. We observed negligible R-loop signal at the GAA STR independent of tract length across all iPSC lines. We find that CRISPR excision of the mutation-length GAA STR is sufficient to de-repress *FXN* but did not affect promoter R-loop signal. Using Hi-C, we observe no major change in long-range chromatin loops formed by *FXN*. Our data are consistent with a model in which mRNA levels of *FXN* correlate with GAA STR tract length and not R-loops or long-range chromatin loops in the pluripotent cellular state.

**Highlights:**

→ R-loop CUT&Tag suggests *FXN* gene expression correlates with GAA STR tract length but not changes in promoter R-loop signal in a human iPSC model of FRDA
→ Negligible R-loop signal at the normal- or mutation-length *FXN* GAA STR tract in iPSCs using R-loop CUT&Tag
→ Long-range chromatin loops formed by *FXN* do not change in normal- or mutation-length iPSCs
→ Excision of the mutation-length GAA STR is sufficient to restore normal-length *FXN* mRNA levels without changes to R-loop signal

**In Brief:** *FRATAXIN* gene expression correlates with GAA STR tract length but not changes in promoter R-loops or long-range chromatin loops in pluripotent human iPSCs from unaffected and FRDA individuals.

## Introduction

Over 50 human disorders are associated with expanded short tandem repeat (STR) tracts (Depienne and Mandel, 2021; Malik et al., 2021). One such example -Friedreich’s ataxia (FRDA) - is one of the most common form of inherited ataxias and is characterized by cardiomyopathy, progressive neurodegeneration, and motor deficit. Upon expansion of the GAA STR in the first intron of the *FXN* gene to greater than 70 GAA units, *FXN* gene expression is reduced and levels of the protein it encodes are diminished (Al-Mahdawi et al., 2006; Campuzano et al., 1996; Doni et al., 2023; Durr et al., 1996). The mechanisms underlying regulation of *FXN* repression in FRDA remain incompletely understood.

Numerous studies have linked pathologic molecular phenotypes with a mutation-length STR. Triplex structures termed R-loops consisting of a RNA:DNA hybrid and displaced single-stranded DNA (ssDNA) have been reported as positively correlated with mutation-length STR expansion (Gerhardt et al., 2016; Groh et al., 2014; Li et al., 2022; Li et al., 2015a; Neil et al., 2018). Aberrant DNA methylation and heterochromatin upstream and downstream of the GAA STR tract have been linked to *FXN*’s allele specific silencing (Al-Mahdawi et al., 2008; Castaldo et al., 2008; Chan et al., 2013; Greene et al., 2007; Herman et al., 2006; Punga and Buhler, 2010; Rai et al., 2008; Rodden et al., 2021; Rodden et al., 2022; Saveliev et al., 2003). A leading model of FRDA emerging from these observations is that mutation-length expansion of the GAA STR tract causes R-loop accumulation, deposition of repressive chromatin marks such as H3K9me3, DNA replication fork disruption, RNA polymerase II stalling, and repressed *FXN* gene expression.

Beyond R-loops, recent studies have indicated a role for dysregulated higher-order 3D genome misfolding in repeat expansion disorders (Alcala-Vida et al., 2021; Malachowski et al., 2023; Sun et al., 2018). In cellular models of mutation-length STR expansion in fragile X syndrome (FXS), long-range enhancer-promoter loops are disrupted around the *FMR1* gene and linked to gene expression silencing (Malachowski *et al*., 2023; Sun *et al*., 2018). In mutation-length cells and tissue samples derived from FXS patients, Megabase-scale domains of the heterochromatin mark H3K9me3 – termed **<u>B</u>**eacons of **<u>R</u>**epeat **<u>E</u>**xpansion **<u>A</u>**nchored by **<u>C</u>**ontacting **<u>H</u>**eterochromatin – are deposited on the X chromosome and autosomes. BREACHes physically connect via trans interactions and silence synaptic plasticity and neural cell adhesion genes linked to neurodevelopmental and autism spectrum disorder (Malachowski *et al*., 2023). Moreover, cut-back of the mutation-length STR to premutation-length with CRISPR is sufficient to refold loops, reverse BREACH signal, and de-repress *FMR1* expression on the X chromosome, thus suggesting that loops, heterochromatin, and STR tract length are linked to gene expression in FXS (Malachowski *et al*., 2023). Beyond FXS, chromatin loop disruption has also been observed in animal models of Huntington’s Disease with a mutation-length CAG tract (Alcala-Vida et al., 2021). Together, these studies provide early data indicating that, at least in models of Huntington’s disease and FXS, mutation-length STR expansion is linked to disruption of the 3D genome.

The extent to which 3D genome and R-loop disruption occurs in mutation-length FRDA is poorly understood. Here, using induced pluripotent stem cells (iPSCs) derived from unaffected, neurotypical donors with normal-length STR tract length and patients diagnosed with mutation-length FRDA, we examined gene expression, R-loop signal, and higher-order chromatin architecture. Using R-loop CUT&Tag (Lyu et al., 2022; Wang et al., 2021; Xu et al., 2023b), we observed R-loop accumulation at the promoter of *FXN* in normal-length iPSCs when the gene is expressed. Consistent with previous reports (Chen et al., 2015; Ginno et al., 2012; Jauregui-Lozano et al., 2022; Sanz et al., 2016; Zhang et al., 2024), we also observed a positive association between R-loop CUT&Tag signal and gene expression genome-wide. Furthermore, we observed an enrichment of R-loop CUT&Tag peaks with promoters and CpG islands as reported in the literature. We also unexpectedly observed similar R-loop signal at the *FXN* promoter in both normal- and mutation-length FRDA patient-derived iPSCs despite significantly decreased gene expression. R-loop signal was absent over the GAA STR tract in all N=2 unaffected and N=2 mutation-length FRDA patient-derived iPSCs. Using Hi-C, we saw no substantial change in the long-range chromatin looping interactions formed by the *FXN* gene in the normal- and mutation-length iPSC lines queried. To assess the causal relationship between STR tract length and gene expression, we used CRISPR to excise the mutation-length GAA STR tract at the *FXN* locus. We observed that expansion from normal- to mutation-length was associated with decreased *FXN* mRNA levels and that CRISPR excision of the GAA STR tract was sufficient for *FXN* de-repression. R-loop signal at the promoter did not change with dramatic GAA STR tract-length dependent changes in *FXN* mRNA levels. Our data report absence of evidence for R-loop signal at the GAA STR as well as persistence of R-loop signal at the *FXN* promoter despite decreased and de-repressed FXN mRNA levels in a human mutation-length iPSC model of FRDA.

## Results

### R-loop CUT&Tag signal is associated with mRNA levels in FRDA patient-derived and neurotypical iPSCs

We analyzed a set of human iPSCs with GAA STR tract lengths ranging from normal-length (<36 repeat units) to mutation-length (>70 repeat units) including N=2 normal-length controls (NL_1 and NL_2), N=2 mutation-length iPSC lines from two distinct patients (ML_1 and ML_2), and N=2 isogenic clones derived from mutation-length samples where the GAA STR tract had been excised using CRISPR-Cas9 (ML-Del_1, ML-Del_2) **(Supplementary Table 1, Figure 1A)**. iPSC lines used for gene expression and R-loops were matched by sex, ethnicity, somatic cell type of origin, and method of reprogramming **(Supplemental Methods, Supplementary Table 1)**. We performed GAA STR PCR to confirm the genotype of each of our iPSCs **(Figure 1B)**. Both our NL and ML-Del iPSC lines had STR lengths below the FRDA mutation-length threshold while our ML iPSCs possess GAA STR tracts exceeding 500 repeat units. Using RNA-seq we confirmed *FXN* was silenced in ML_1 and ML_2 while ML-Del_1 and ML-Del_2 displayed mRNA levels similar to NL_1 and NL_2 **(Figure 1C)**. Thus, we validated a robust human model system of expansion and cutback of a mutation-length GAA STR tract in a FRDA patient genetic background.

**Figure 1.**
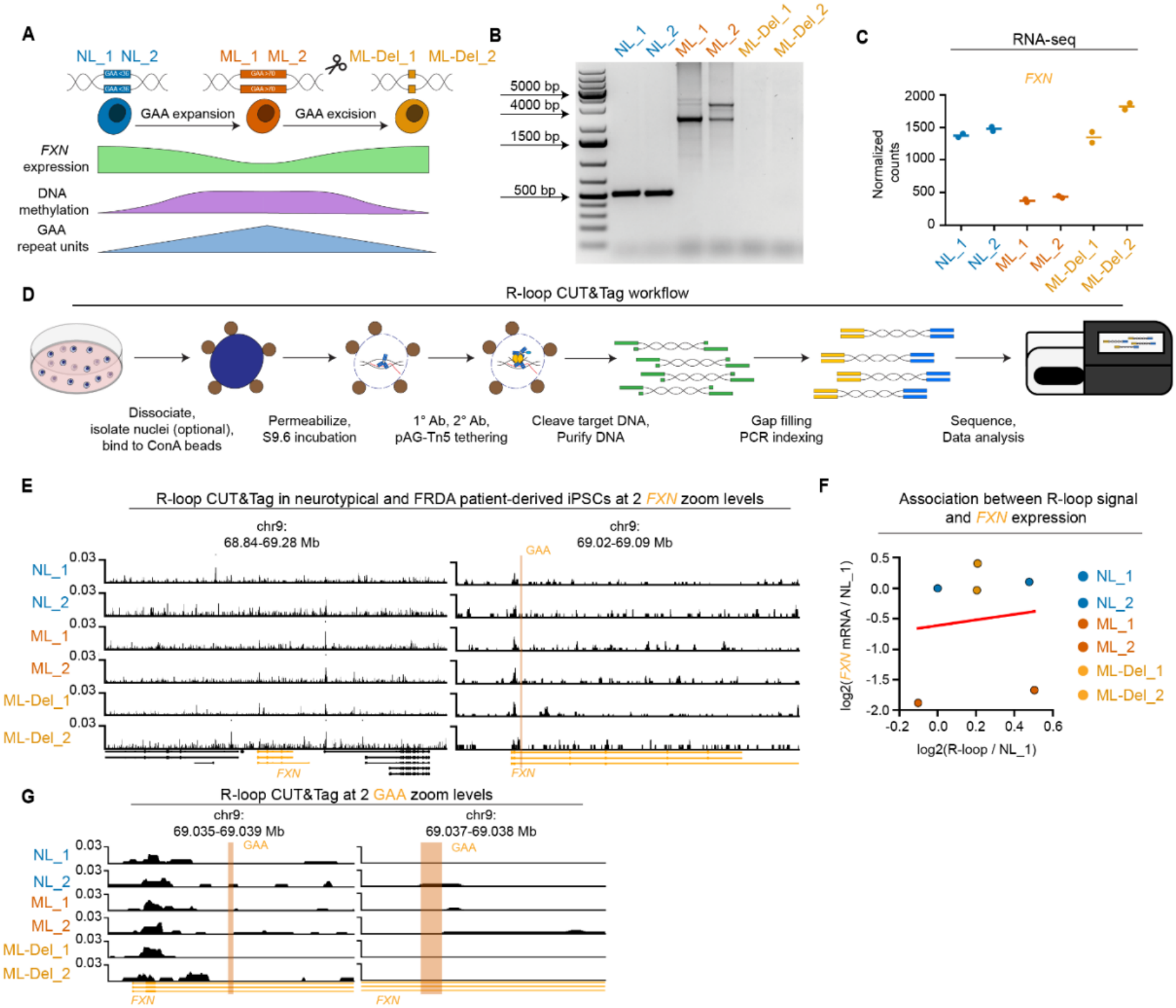
R-loop signal is observed by R-loop CUT&Tag at the *FXN* promoter independent of gene expression changes due to mutation-length GAA STR tract expansion or excision. **(A)** Schematic depicting our human model system including two replicates of normal-length (NL-1, NL-2), FRDA patient-derived mutation-length (ML-1, ML-2), and isogenic GAA STR-excised (ML-Del-1, ML-Del-2) human iPSCs. **(B)** PCR-amplified GAA STR tract length showing unaffected, mutation-length, and excised GAA STR tracts at the *FXN* gene in NL, ML, and ML-Del iPSC lines, respectively. **(C)** DESEQ2-normalized RNA-seq counts of *FXN* mRNA levels in human iPSCs. **(D)** Schematic of R-loop CUT&Tag method for *in situ* profiling of R-loop signal using Tn5 tagmentation. **(E)** R-loop CUT&Tag in human iPSCs at broad (left) and narrow (right) zoom levels over the *FXN* locus. GAA STR, orange vertical line. R-loop peak calls, black horizontal bars. **(F)** R-loop signal at the promoter in human iPSCs against the RNA-seq signal at *FXN*. **(G)** R-loop CUT&Tag signal directly over the GAA STR tract at two different zooms.

We hypothesized that decreased mRNA expression in ML_1 and ML_2 would correlate with reduced R-loop signal at the *FXN* locus. To assay R-loop signal, we performed R-loop CUT&Tag in our NL, ML, and ML-Del iPSC lines **(Figure 1D, Experimental Methods)**. We unexpectedly observed high levels of R-loop signal at the *FXN* promoter across all 6 iPSC lines with no apparent qualitative change based on GAA STR tract length (**Figure 1E**). The strength of R-loop signal change at the promoter did not correlate with changes in *FXN* mRNA levels (**Figure 1F**). We also examined R-loops spanning genomic regions upstream and downstream of the GAA STR tract at multiple zoomed-in resolutions and found negligible signal across all six of our iPSC lines (**Figure 1G).** Our data suggest that promoter-localized R-loop CUT&Tag signal persists at the *FXN* locus in mutation-length iPSCs despite diminished mRNA levels. We also observe absence of evidence of R-loop signal at the GAA STR tract across all human iPSC lines.

### Changes in promoter-localized R-loop signal genome-wide are associated with changes in mRNA levels

We next examined the relationship between R-loop CUT&Tag signal and RNA levels genome-wide. We focused our search space on promoters by categorizing genes as coding or long-non-coding (n=54,977) and defined their promoters as -3 kb upstream to +1 kb downstream from the transcription start site (**Experimental Methods**). We observed a weak correlation between TPM-normalized RNA-seq counts and R-loop signal at gene promoters for protein-coding genes and long non-coding genes (**Supplementary Figure 1A)**. Moreover, no clear correlation was observed between RNA-seq counts and R-loop signal at the gene body (**Supplementary Figure 1B**). We stratified promoters into quintiles based on TPM-normalized RNA-seq signal and observed negligible R-loop signal when genes were off and increasingly higher R-loop signal upon increasing RNA expression strata (**Supplementary Figure 1C**). We also stratified our promoters based on normalized R-loop CUT&Tag signal. We observed little to no RNA-seq signal across the first 3 quintiles and strong increase in RNA-seq counts in the last 2 quintiles of R-loop signal **(Supplementary Figure 1D)**. Our data are consistent with an interpretation in which R-loop signal at promoters is a strong read-out of whether or not the gene is expressed but a poor read out of the degree of expression. Thus, our working model is that R-loop signal may serve as a binary marker rather than scaling linearly with mRNA levels, both at *FXN* and genome-wide.

### R-loop CUT&Tag peaks are preferentially localized at promoters of genes linked to stress and regulatory responses while FRDA only peaks are enriched for known deficiencies

We next set out to identify features of R-loop peaks across different GAA STR states. We identified R-loop peaks in each iPSC line using MACS2 and permissive, intermediate, and conservative thresholds (**Supplementary Figure 2A, Experimental Methods**). We created a list of reproducible peaks detected in both replicates for each genotype at each threshold. We identified 54,442, 17,476, and 7402 reproducible peaks in normal-length iPSCs, 31,552, 8,288, and 4,087 reproducible peaks in mutation-length iPSCs, and 29,539, 10,717, and 4,385 reproducible peaks in GAA-excised iPSCs with permissive, moderate, and strict thresholds, respectively.

Using only R-loop peaks reproducible across replicates of the same condition, we computed categories of differential R-loop signal among genetic backgrounds (**Figure 2A**). We found 35,249, 10,919, 4368 normal-length only peaks, 13,620, 2,539, 1,098 mutation-length only peaks, 12,431, 3,885, and 1,256 GAA-excised only peaks, and 8,924, 3,745, 1956 invariant peaks with permissive, moderate, and strict thresholds, respectively (**Figure 2A-B**). Visual inspection confirmed clear reproducible peak annotation across replicates (**Figure 2B**). Consistent with previous reports, a large proportion of reproducible peaks across all GAA STR tract lengths and thresholds were annotated as CpG-island promoter-, non-CpG-island promoter-, or intron-localized (**Figure 2C, Supplementary Figure 2B-C**). R-loops were strongly enriched in CpG-island promoters, non-CpG-island promoters, and slightly enriched in introns (**Supplementary Figure 2D**). Stricter thresholding parameters resulted in elevated proportions of promoter-associated peaks relative to lenient thresholds (**Supplementary Figure 2B-C**). Together, our data indicate that R-loop CUT&Tag signal is preferentially enriched at promoter elements localized with or without CpG-islands relative to other genome features regardless of genotype and thresholding stringency.

**Figure 2.**
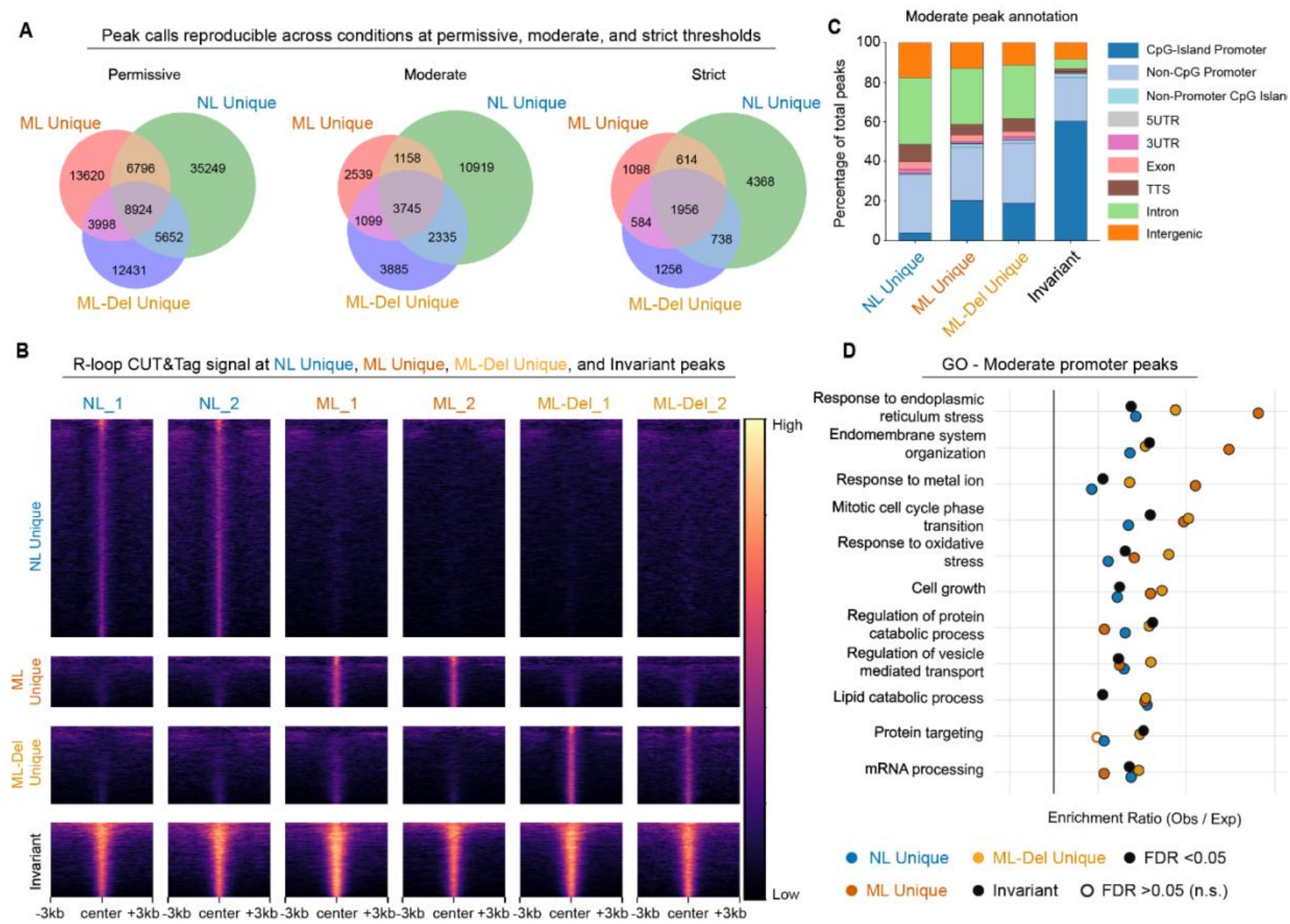
R-loop CUT&Tag signal correlates with gene expression on/off states genome-wide. **(A)** Differential, reproducible R-loop CUT&Tag peak calls across permissible, moderate, and strict thresholds. **(B)** Pileup R-loop CUT&Tag signal across NL unique, ML unique, ML-Del unique, and invariant using moderate thresholding. **(C)** Feature enrichment for R-loop CUT&Tag peak calls using moderate thresholding for NL unique, ML unique ML-Del unique, and invariant. **(D)** GO enrichment analysis using NL unique, ML unique, ML-Del unique, and invariant peaks from moderate thresholding.

We questioned whether our four classes of GAA STR-length dependent R-loops showed bias toward any categories of genes. We conducted gene ontology analyses on invariant, ML unique, NL unique, and ML-Del unique R-loop promoter peaks. We found promoter peaks across all groups were statistically enriched for stress and regulatory responses such as cell cycle regulation and mRNA processing. Interestingly, ML unique peaks were statistically enriched for processes with known FRDA associations, such as ER stress and metal ion regulation (**Figure 2D)**. Overall, these data confirm previously known regulatory roles for R-loops while showing FRDA-specific enrichment of R-loops associated with pathological biological processes in FRDA.

### GAA STR tract excision results in limited genome-wide differential gene expression

To investigate genome-wide gene expression impacts due to changes in GAA STR expansion and cutback, we conducted genome-wide differential gene expression analyses between ML, NL, and ML-Del hiPSC cell lines. Using an FDR of 5%, we found 476 and 560 genes upregulated relative to NL in ML and ML-Del cell lines and 342 and 370 genes were downregulated relative to NL in ML and ML-Del, respectively **(Figure 3A-B, Experimental Methods)**. At an FDR of 5%, we only detected a negligible number of 46 upregulated and 25 downregulated genes in ML compared to ML-Del hiPSCs lines **(Figure 3C)**. Our data suggest that excising the GAA STR tract does not have a broad genome-wide impact gene expression in iPSCs.

**Figure 3.**
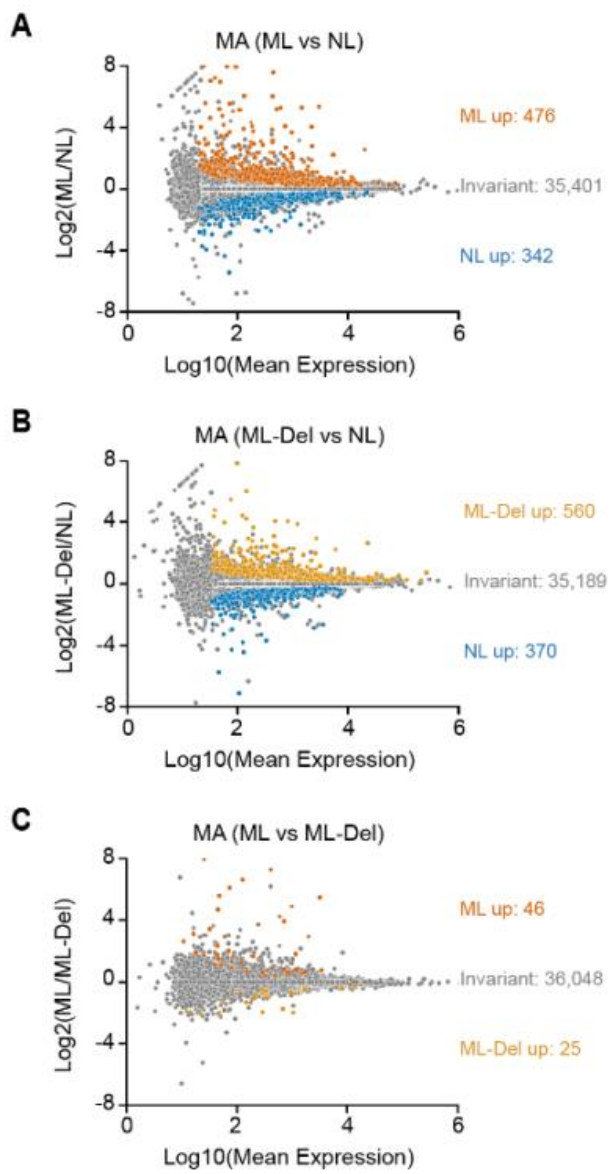
Minimal genome-wide changes in gene expression between the mutation-length and excised GAA STR tract in FRDA patient-derived induced pluripotent stem cells. **(A-C)** M-A plots showing genome-wide differential gene expression between **(A)** mutation-length (ML) and normal-length (NL), **(B)** excised mutation-length (ML-Del) and NL, and **(C)** ML and ML-Del (**Supplementary Methods**). Pvalues, Deseq2 likelihood ratio test, Benjamini-Hochberg multiple testing correction at FDR 5%.

### The fold change in R-loop signal is associated with expression -on/-off states at R-loop peaks

We further set out to investigate the relationship between changes in R-loop CUT&Tag signal and changes in RNA levels. We specifically used the ML unique, ML-del unique, NL unique, and genotype-invariant peak sets and focused on genes within those four classes of reproducible R-loops with peaks at promoters (**Figure 4A**). We compared fold change mRNA expression between ML-Del and ML with fold change R-loop signal across ML-Del unique, invariant, and ML peaks (**Figure 4A, top row**). R-loop fold changes clearly shifted across our three peak stratifications as expected. However, RNA-seq fold change appeared largely independent of R-loop fold change. We performed the same analysis between NL and ML and observed a similar independence (**Figure 4A, bottom row**). The lack of direct linear correlation recapitulates our findings that R-loop strength is more closely associated with gene expression on/off states rather than mRNA abundance levels.

**Figure 4.**
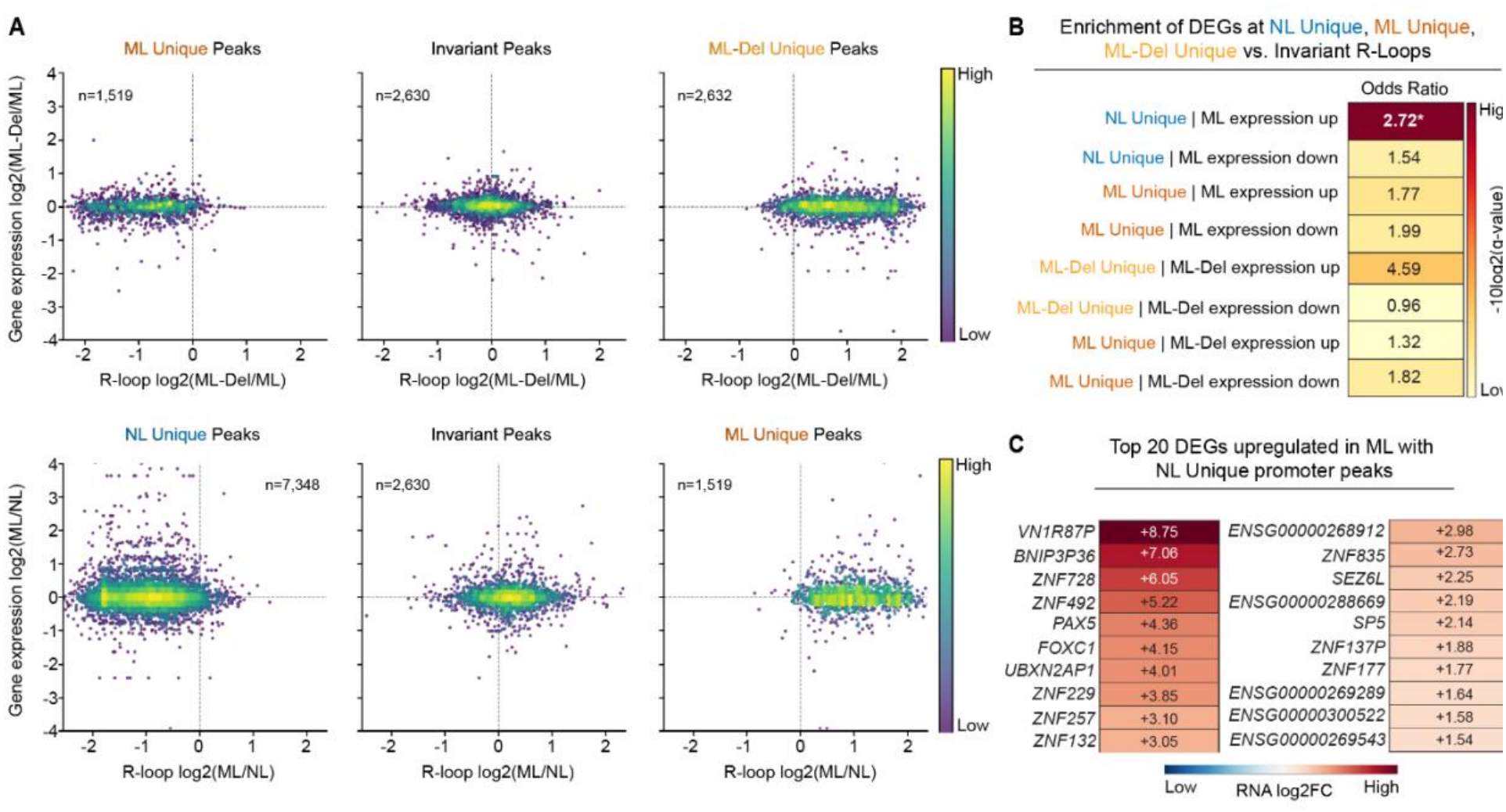
Promoter R-loop signal reduction genome-wide in mutation-length expanded FRDA iPSCs is associated with gene expression upregulation. **(A)** Comparative analysis of log2 fold changes in R-loop CUT&Tag signal and gene expression between ML-Del and ML (top) and ML and NL (bottom) across ML-Del unique, invariant, and ML peaks. **(B)** Enrichment of differentially expressed genes (DEGs) associated with NL unique, ML unique, and ML-Del unique R-loop CUT&Tag promoter peaks, compared to invariant promoter peaks. Pvalues, Fisher’s Exact Test, Benjamini-Hochberg multiple testing correction, FDR 5%. **(C)** Heatmap of log2 fold change in gene expression (ML/NL iPSCs) for the top 20 upregulated genes associated with NL unique promoter-localized R-loop CUT&Tag peaks.

### R-loops displaced in FRDA patient-derived iPSCs are associated with upregulated expression

We next examined the relationship between differential R-loop peaks and differential gene expression levels. We constructed 2x2 contingency tables to evaluate whether NL unique, ML unique, or ML-Del unique peaks were likely to be associated with higher or lower gene expression in either condition (**Supplementary Figure 2E)**. We found NL unique peaks were statistically enriched in genes that were upregulated in ML cell lines, suggesting a subset of genes lose R-loop signal in FRDA patient-derived cell lines while their expression increases (**Figure 4B**). We examined the top 20 differentially expressed genes relative to their fold change values and found zinc-finger genes represented 8/20 genes that have the strongest upregulation upon losing R-loop signal (**Figure 4C**). Our data suggest a potential anti-correlation between R-loop signal lost at promoters and upregulation of specific genes encoding zinc fingers in FRDA patient-derived iPSCs.

### Long-range chromatin looping of the FXN gene are not substantially disrupted in FRDA iPSCs

Recently, we reported loop miswiring in fragile X syndrome FXS) at the *FMR1* locus upon expansion of the CGG STR tract to mutation-length (Malachowski *et al*., 2023). To assess if similar chromatin folding disruptions occur in other repeat expansion diseases such as FRDA. As a small initial pilot, we generated Hi-C libraries in a commercially available, neurotypical iPSC line, NL_3, and in ML_1. Unlike our observations in FXS patient-derived iPSCs, we did not observe substantially changes to loops or boundaries of topologically associating domains around the *FXN* locus between normal-length and mutation-length iPSCs **(Figure 5A-B)**. Additionally, we analyzed the log2 fold change in interaction frequency between ML_1 and NL_3. We observed no substantial change in TAD boundaries or loops **(Figure 5C)**. To further assess if gene expression changes occurred around the *FXN* locus, we analyzed the expression of genes 700 kb upstream and downstream of the *FXN* gene. We found no changes in gene expression **(Supplementary Figure 3A)**. Our results suggest that the mutation-length GAA STR tract has no clear correlation with changes in 3D chromatin loops formed by the *FXN* gene in the pluripotent human iPSC lines we queried.

**Figure 5.**
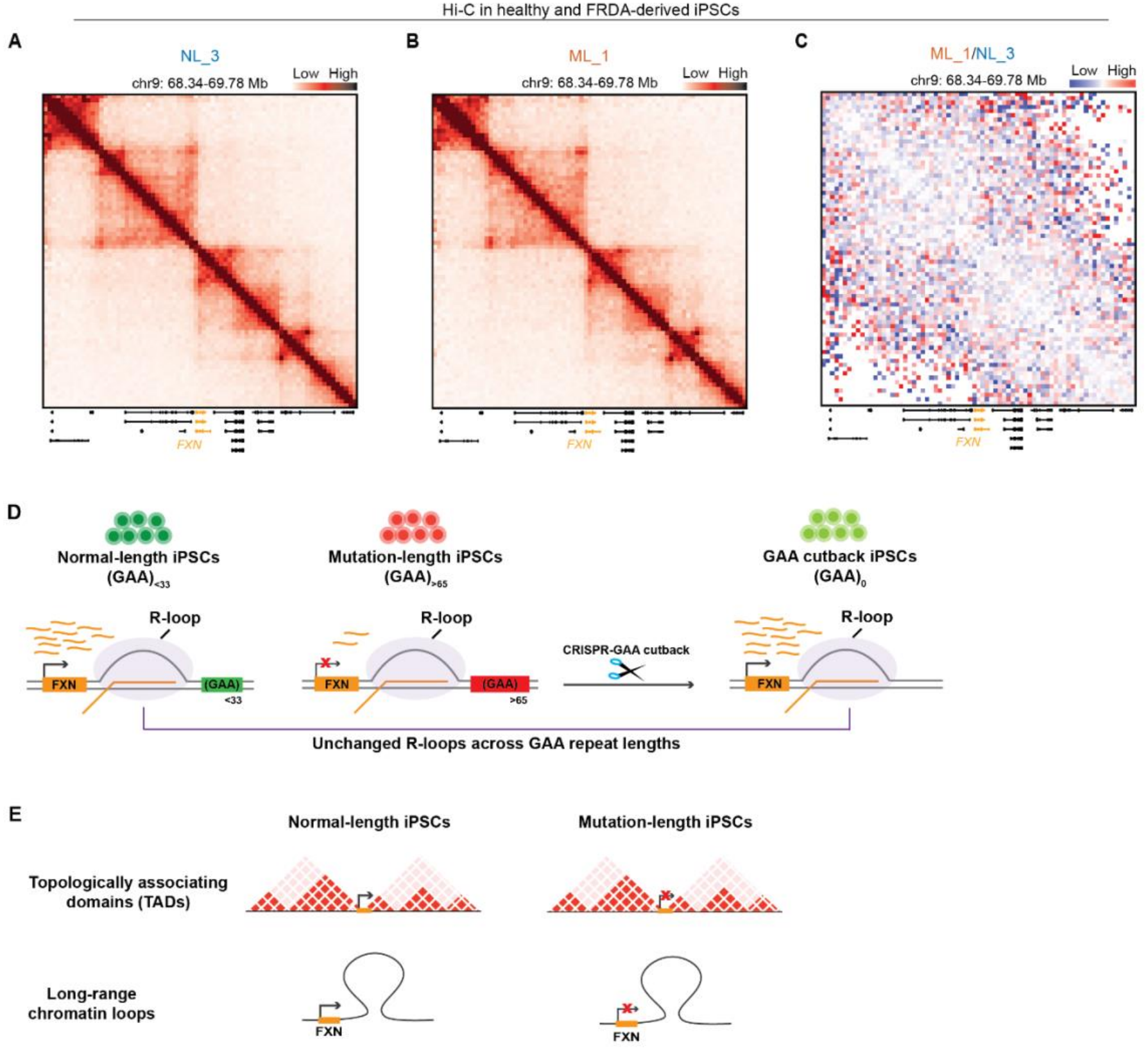
Schematic model of interplay among the mutation-length GAA short tandem repeat, FRATAXIN gene expression, promoter R-loop signal, and long-range looping interactions in a human induced pluripotent stem cell model of Friedreich’s Ataxia. **(A-B)** Hi-C heatmaps showing chromatin interaction frequencies at the *FXN* locus in **(A)** an unaffected, normal-length iPSC line (NL_3) and **(B)** an FRDA patient-derived iPSC line (ML_1). **(D)** Log2 difference in interaction frequency between ML_1 and NL_3 at the *FXN* locus. **(E)** Schematic representation of *FXN* expression and R-loops in normal-length, mutation-length, and CRISPR-GAA cutback iPSCs. Orange wavy lines represent *FXN* mRNA and purple shading highlights unchanged R-loops at *FXN* promoter across GAA STR tract lengths. **(F)** Schematic representation of higher-order chromatin loops at the *FXN* locus in normal-length and mutation-length iPSCs.

## Discussion

Emerging evidence suggests that further inquiry into the correlative relationship between R-loops and the mutation-length GAA STR tract is needed. Using human induced pluripotent stem cell (iPSC) lines with normal-length, mutation-length, and excised GAA STR tracts, we investigated R-loop signal, mRNA levels, and higher-order chromatin folding both at the *FXN* locus and genome-wide. Using R-loop CUT&Tag, we find that the changes in expression of the *FXN* gene expression correlate with GAA STR length, including decreasing mRNA levels upon mutation-length expansion and causal de-repression upon tract excision (**Figure 5D**). R-loop signal and long-range chromatin loops at the *FXN* promoter remain constant despite substantial changes in STR tract length and gene expression (**Figure 5D**). Our data are consistent with a working model in which *FXN* gene expression is causally governed by GAA STR tract length but not changes in promoter R-loops or long-range chromatin loops, at least in a pluripotent human iPSC model of FRDA.

Several methods, including DRIP-seq, DRIPc-seq, R-ChIP, MapR, SMRF-seq, and spKAS-seq, have been developed to profile genome-wide R-loop distribution (Chen et al., 2017; Ginno *et al*., 2012; Malig et al., 2020; Sanz and Chédin, 2019; Wu et al., 2022; Yan et al., 2019). In this study, we used R-loop CUT&Tag, which enables sensitive, high-resolution mapping of native R-loops using relatively few cells to characterize R-loop landscape in FRDA iPSCs (Wang *et al*., 2021). Our genome-wide R-loop CUT&Tag analyses showed that R-loop peaks are preferentially localized at promoters co-localized with CpG or non-CpG islands across all iPSC groups, in agreement with previous studies (Ginno *et al*., 2012; Sanz *et al*., 2016). Our data showed that although promoter R-loop signal was positively associated with mRNA levels genome-wide, this correlation was relatively weak across all iPSC groups used in the study. Interestingly, we observed strong R-loop signal at the *FXN* promoter in normal-length, mutation-length and CRISPR-edited iPSC lines despite significant differences in *FXN* mRNA levels. Previous reports suggest that R-loop signal at promoters more closely reflect local transcriptional activity and RNA polymerase II pausing but not the abundance of mature mRNA (Chen *et al*., 2017; Stork et al., 2016; Xu et al., 2023a). Furthermore, studies in FRDA showed that mutation-length expansion of GAA repeats is associated with impaired transcriptional elongation and premature transcription termination (Li *et al*., 2015a; Punga and Buhler, 2010). Our findings, coupled with previous reports, suggest that future technological advances enabling multimodal profiling of R-loops and nascent RNA in the same single cells may shed light on the link between R-loops, transcription initiation, pausing, and elongation. Together, these findings may explain our observation that R-loop signal persists at the *FXN* promoter in normal-length, mutation-length and CRISPR-edited iPSCs despite substantial differences in *FXN* mRNA levels.

Our Hi-C analysis revealed that long-range chromatin loops and TAD boundaries at the *FXN* locus remain intact in FRDA iPSCs. Similarly, a previous study using Huntington’s disease and myotonic dystrophy type 1 patients derived cell lines showed that 3D chromatin interactions at the *HTT* and *DMPK* loci remain stable despite mutation-length expansion of CAG and CTG repeats, respectively (Ruiz Buendía et al., 2020). In contrast, previous studies in FXS showed that mutation-length expansion of the CGG STR tract is associated with severe disruption of 3D genome folding at the FMR1 locus and other genomic regions (Malachowski *et al*., 2023; Sun *et al*., 2018). Together, these observations suggest that disruption of 3D genome folding is not a universal feature of repeat expansion disorders but may instead depend on the repeat sequence, genomic context, or cell type.

Our findings further suggest that *FXN* mRNA levels in FRDA iPSCs may be most predicted by GAA STR tract length. Our data indicated that excision of mutation-length GAA repeats restores *FXN* expression to close to normal-length levels whereas R-loops remain unchanged. Similarly, previous studies in FRDA showed that excision of mutation-length GAA STR tract is associated with restoration of *FXN* expression (Lai et al., 2019; Li et al., 2015b). By contrast, in FXS, removal of mutation-length CGG repeats does not always restore *FMR1* expression (Aviel et al., 2026; Xie et al., 2016). Given the expensive disruption of 3D genome folding in FXS, restoration of *FMR1* expression may also require the rewiring of long-range chromatin loops or removal of Mb-scale heterochromatin domains termed BREACHes (Malachowski *et al*., 2023; Sun *et al*., 2018). Together, our data suggest that removal of the mutation-length GAA STR tract alone can be sufficient to restore *FXN* expression to normal levels at least in our FRDA-patient derived iPSC model.

We also examined the effect of the primary *FXN* GAA STR tract cutback on genome-wide gene expression. We observed an unexpected anti-correlation between lost R-loop promoter peaks and increased gene expression in FRDA patient-derived iPSCs with mutation-length GAA STR tract. By contrast, we observed limited changes in genome-wide differential gene expression when comparing mutation-length and CRISPR-excised cell lines. We also observed no clear statistically significant association between R-loop differential peaks and differential gene expression in the mutation-length versus CRISPR-excised iPSC line comparison. Previous studies have suggested that excision of the mutation-length GAA tract is associated with substantially more changes in gene expression in iPSC-derived neurons and cardiomyocytes than we observe in our study (Dionisi et al., 2023; Lai *et al*., 2019; Li *et al*., 2015b). Together, our results and others might suggest that the effect of mutation-length GAA STR expansion and cutback on global gene expression may vary depending on the cell type and stage of development and lineage commitment.

Collectively, our findings support a model in which *FXN* expression is primarily determined by GAA STR tract length rather than changes in promoter-associated R-loops or long-range chromatin interaction in FRDA patient-derived iPSC model system. Although beyond the scope of this study, extending these investigations to cell types that are affected in FRDA may provide additional insights into the relationship among GAA STR tract length, R-loop genome-wide distribution, higher-order chromatin folding, and gene expression changes.

## Acknowledgements

We thank members of the Cremins lab, members of the Friedreich’s Ataxia Research Alliance, Dr. Elisabetta Soragni (Friedreich’s Ataxia Research Alliance), Dr. Jennifer Farmer (Friedreich’s Ataxia Research Alliance), and Dr. Sanjay Bidichandani (University of Oklahoma Medical School) for helpful discussions.

## Code & Data availability

- All raw data, tables of processed data, and code will be released upon publication.

