## Supplementary Information for "Characterization of R loops and long-range chromatin loops at the *FXN* locus in an induced pluripotent stem cell model of Friedreich’s Ataxia"

Supplementary Information & STAR Methods


Thomas Malachowski[1,2,3,5,6*], Ravi Boya[1,2,3,5,6*], Jill S. Napierala[4], Marek Napierala[4], Jennifer E. Phillips-Cremins[1,2,3,5,6,$]

**Affiliations:**

1 Department of Bioengineering, University of Pennsylvania, Philadelphia, PA

2 Epigenetics Institute, Perelman School of Medicine, University of Pennsylvania

3 Department of Genetics, Perelman School of Medicine, University of Pennsylvania

4 Department of Neurology, Peter O’Donnell Brain Institute, UT Southwestern Medical Center, Dallas, TX

5 Department of Genetics, Washington University School of Medicine, St. Louis, MO

6 Department of Neuroscience, Washington University School of Medicine, St. Louis, MO

*Equal co-first authors

$Correspondence: Email: jennifer.cremins@wustl.edu

### Supplementary Tables

**Supplementary Table 1.** Cell lines used in Malachowski, Boya, et al.
*table provided upon publication

**Supplementary Table 2.** Sequencing depth and mappability for sequencing datasets generated in Malachowski, Boya, et al.
*table provided upon publication

**Supplementary Table 3.** Differential gene expression lists for Malachowski, Boya, et al.
*table provided upon publication

**Supplementary Table 4.** R-loop peak call lists for Malachowski, Boya, et al.
*table provided upon publication

**Supplementary Table 5.** Custom Illumina index primers and GAA short tandem repeat PCR primers used in Malachowski, Boya, et al.
*table provided upon publication

### Supplementary Figures

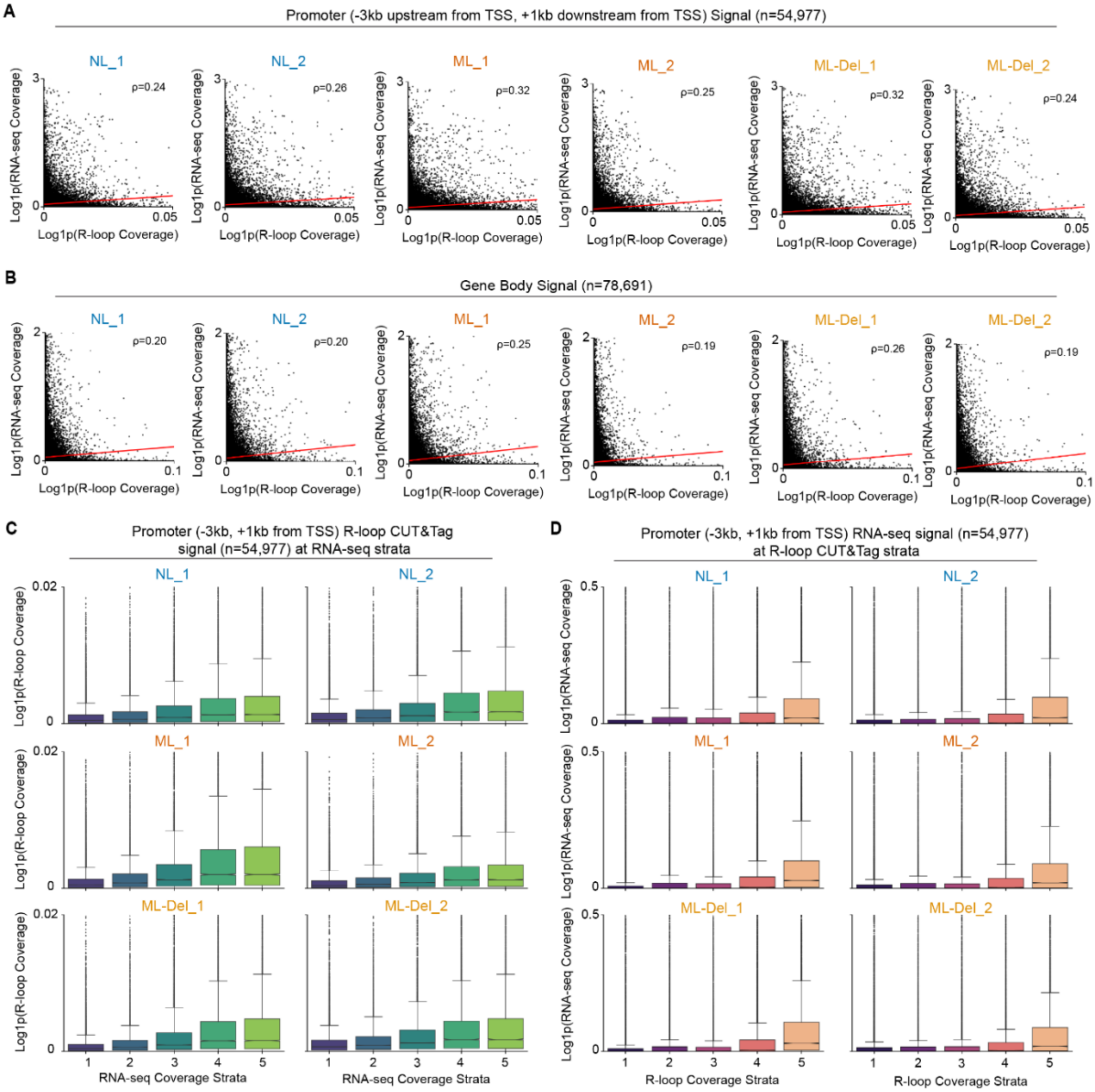



**Supplementary Figure 1. R-loop signal measured by R-loop CUT&Tag is associated with expressed genes.**

**(A)** TPM-normalized RNA-seq bigwig coverage vs R-loop bigwig signal across promoters from protein coding genes and lncRNA (N=54,977).

**(B)** TPM-normalized RNA-seq bigwig coverage vs R-loop bigwig signal across all gene bodies (N=78,691).

**(C)** R-loop bigwig signal across promoters from protein coding genes and lncRNA (N=54,977) after stratifying equally into quintiles based on RNA-seq signal.

**(D)** RNA-seq bigwig signal across promoters from protein coding genes and lncRNA (N=54,977) after stratifying equally into quintiles based on R-loop CUT&Tag signal.

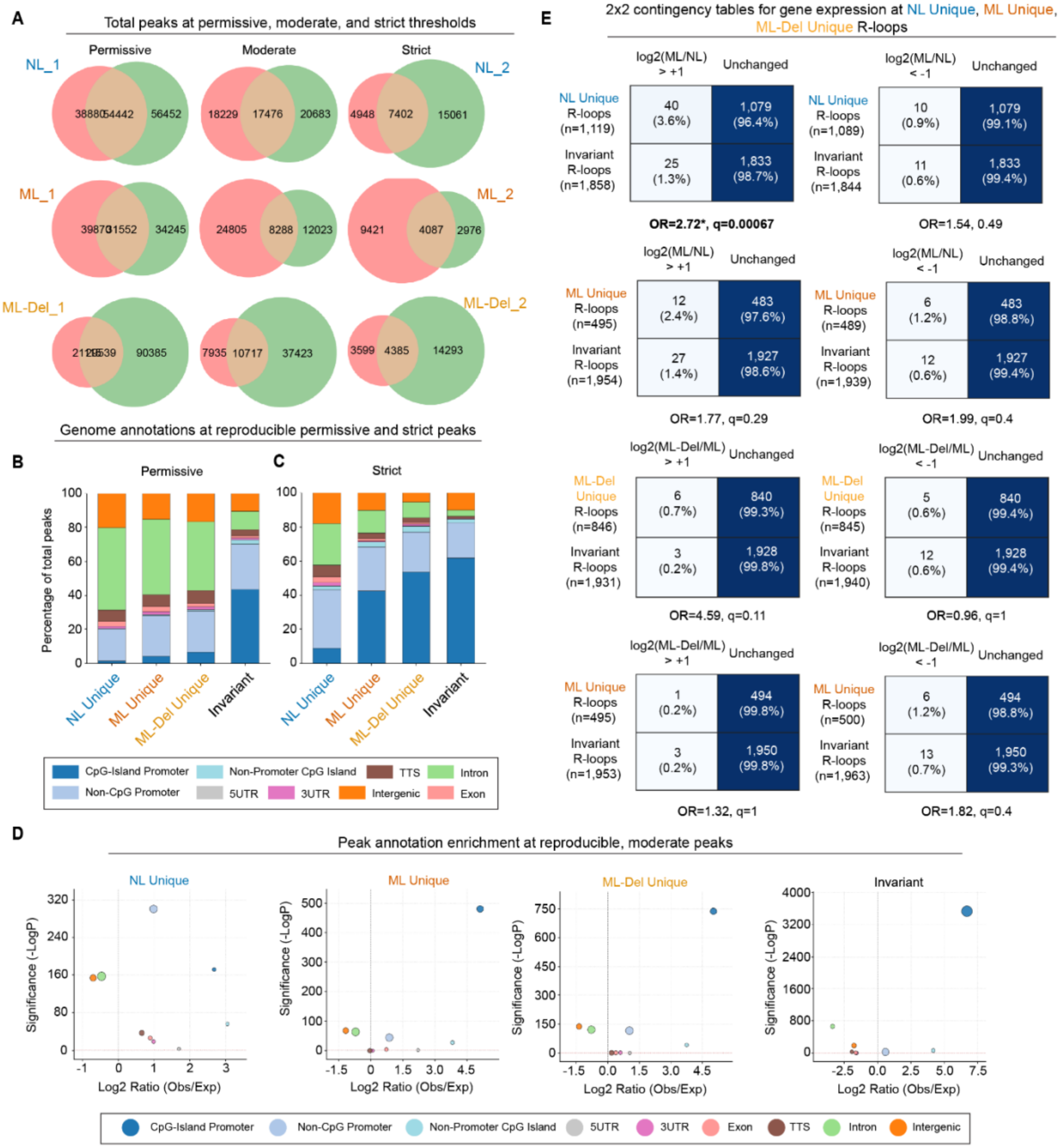


**E** 2x2 contingency tables for gene expression at NL Unique, ML Unique, ML-Del Unique R-loops

| | log2(ML/NL) > +1 | Unchanged |
|---|---|---|
| NL Unique R-loops (n=1,119) | 40 (3.6%) | 1,079 (96.4%) |
| Invariant R-loops (n=1,858) | 25 (1.3%) | 1,833 (98.7%) |

**OR=2.72*, q=0.00067**

| | log2(ML/NL) < -1 | Unchanged |
|---|---|---|
| NL Unique R-loops (n=1,089) | 10 (0.9%) | 1,079 (99.1%) |
| Invariant R-loops (n=1,844 | 11 (0.6%) | 1,833 (99.4%) |

OR=1.54, 0.49

| | log2(ML/NL) > +1 | Unchanged |
|---|---|---|
| ML Unique R-loops (n=495) | 12 (2.4%) | 483 (97.6%) |
| Invariant R-loops (n=1,954) | 27 (1.4%) | 1,927 (98.6%) |

OR=1.77, q=0.29

| | log2(ML/NL) < -1 | Unchanged |
|---|---|---|
| ML Unique R-loops (n=489) | 6 (1.2%) | 483 (98.8%) |
| Invariant R-loops (n=1,939) | 12 (0.6%) | 1,927 (99.4%) |

OR=1.99, q=0.4

| | log2(ML-Del/ML) > +1 | Unchanged |
|---|---|---|
| ML-Del Unique R-loops (n=846) | 6 (0.7%) | 840 (99.3%) |
| Invariant R-loops (n=1,931) | 3 (0.2%) | 1,928 (99.8%) |

OR=4.59, q=0.11

| | log2(ML-Del/ML) < -1 | Unchanged |
|---|---|---|
| ML-Del Unique R-loops (n=845) | 5 (0.6%) | 840 (99.4%) |
| Invariant R-loops (n=1,940) | 12 (0.6%) | 1,928 (99.4%) |

OR=0.96, q=1

| | log2(ML-Del/ML) > +1 | Unchanged |
|---|---|---|
| ML Unique R-loops (n=495) | 1 (0.2%) | 494 (99.8%) |
| Invariant R-loops (n=1,953) | 3 (0.2%) | 1,950 (99.8%) |

OR=1.32, q=1

| | log2(ML-Del/ML) < -1 | Unchanged |
|---|---|---|
| ML Unique R-loops (n=500) | 6 (1.2%) | 494 (98.8%) |
| Invariant R-loops (n=1,963) | 13 (0.7%) | 1,950 (99.3%) |

OR=1.82, q=0.4

**Supplementary Figure 2. Reproducible R-loop CUT&Tag peaks exhibit preferential promoter enrichment across genotypes and peak-calling thresholds.**

**(A)** R-loop CUT&Tag peak calls showing reproducibility between replicates across permissible, moderate, and strict thresholds.

**(B, C)** Genomic annotations of reproducible, permissive **(B)** and strict **(C)** R-loop CUT&Tag peak calls across NL unique, ML unique, ML-Del unique, and invariant classifications.

**(D)** Genomic feature enrichment at reproducible, moderate R-loop CUT&Tag peak calls across NL unique, ML unique, ML-Del unique, and invariant classifications.

**(E)** Contingency table analysis of differentially expressed genes localized with NL unique, ML unique, and ML-Del R-loop CUT&Tag promoter peaks compared to invariant promoter peaks.

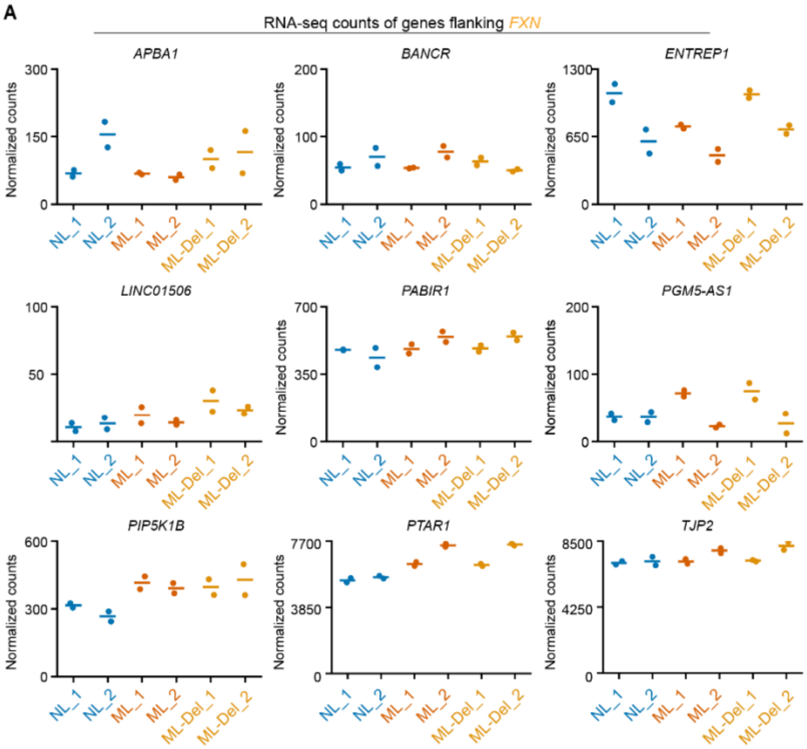


**Supplementary Figure 3. GAA STR expansion is not associated with altered mRNA levels of genes flanking the *FXN* locus our FRDA human iPSC lines.**
**(A)** RNA-seq counts of genes +/- 700 kb of the *FXN* gene after normalizing counts using DESEQ2 median-of-ratios.

### RESOURCE AVAILABILITY

#### Lead contact

Further information and requests for resources, reagents, or other materials should be directed to and will be addressed by the lead contact, Dr. Jennifer E. Phillips-Cremins (jennifer.cremins@wustl.edu).

#### Materials availability

All unique reagents generated in this study are available from the lead contact with a completed Materials Transfer Agreement upon reasonable request.

#### Code & Data availability

- All raw data, tables of processed data, and code will be released upon publication.

#### Methods Reproducibility

Some of the methods described below have been detailed in our own previous manuscripts (Beagan et al., 2017; Beagan et al., 2016; Beagan et al., 2020; Calderon et al., 2022a; Calderon et al., 2022b; Chandrashekar et al., 2024; Dekker et al., 2026; Emerson et al., 2022a; Emerson et al., 2022b; Fernandez et al., 2020; Gilgenast and Phillips-Cremins, 2019a; b; Girdhar et al., 2022; Guo et al., 2025; Guo et al., 2026; Hsu et al., 2017; Huang et al., 2019; Kim et al., 2019; Kim et al., 2018; Kwon et al., 2022; Malachowski et al., 2023; Maury et al., 2023; Modrek et al., 2026; Norton et al., 2018a; b; Paranjapye et al., 2025; Park et al., 2023; Patel et al., 2025; Pham et al., 2025; Phillips-Cremins and Corces, 2013; Phillips-Cremins et al., 2013; Su et al., 2026; Sun et al., 2018; Titus et al., 2024; Waldman et al., 2025; Xu et al., 2025; Zhang et al., 2020; Zhang et al., 2019). This study involved substantially new technology development and new methods. However, in cases where we re-tooled existing lab experimental or technological frameworks, we provide similar methodological details here as in methods sections of previous manuscripts to ensure reproducibility and clarity.

### EXPERIMENTAL MODELS AND SUBJECT DETAILS

#### *Human induced pluripotent stem cell (hiPSC) culture*

We obtained ML_1, ML_2, ML-Del_1, and ML-Del_2 hiPSCs from Dr. Marek Napierala’s lab and NL_1 and NL_2 hiPSCs from Fulcrum Therapeutics. We purchased NL_3 from Cedars Sinai. Fulcrum Therapeutics routinely tested all iPSCs for morphology, pluripotency markers, karyotype instability, and GAA repeat length before shipping to us. We cultured hiPSCs as previously described (Malachowski *et al.*, 2023). Briefly, we cultured hiPSCs in mTeSR Plus media (STEMCELL Technologies, 100-0276) supplemented with 1% (v/v) penicillin-streptomycin (Gibco, 15140122) on Matrigel hESC Qualified-Matrix (Corning, 354277) coated plates at 37°C and 5 % $CO_2$. We passaged hiPSCs every 4-5 days when colonies reached 70-80 % confluency to prevent independent colonies from merging. During passaging, we treated hiPSCs with Versene solution (Gibco, 15040066) and incubated at 37°C for 4-6 minutes. We dissociated colonies with gentle shaking and inactivated Versene by adding equal volume of mTeSR Plus medium. We re-plated cells on Matrigel coated plates at a 1:8 to 1:10 ratio depending on confluency. We coated plates with 1:70-1:90 diluted (v/v) Matrigel hESC-Qualified Matrix in DMEM/F-12 (Gibco, 11320033) depending on the lot concentration and incubated at room temperature for at least for 1 hour before plating hiPSCs. We confirmed the pluripotency state of iPSCs by visualizing colony morphology under the microscope and by RNA-seq gene expression analysis for pluripotency markers. All cell line information is provided in **Table S1**.

### METHOD DETAILS

#### *PCR amplification of GAA repeats at FXN*

We performed PCR amplification to estimate the number of GAA repeats in our hiPSCs as described previously (Li et al., 2015). To harvest hiPSCs for genomic DNA isolation, we removed culture media and washed cells with 1XPBS (Corning, 21-040-CV). We added Accutase (Thermo Fisher Scientific, A1110501) to detach cells and incubated at 37°C for 3-5 minutes. We added equal volume of 1XPBS and transferred the cell suspension into a tube. We counted cells using Countess 3 Automated Cell Counter and collected cells by centrifuging at 250 xg for 3 minutes at room temperature. We isolated genomic DNA from 2 million cells using GeneJET Genomic DNA Purification Kit (Thermo Scientific, K0721) according to the manufacturer’s instructions. To perform PCR reactions, we transferred 28 µl of FailSafe PCR 2X PreMix D (Epicentre, FSP995D) into a PCR tube. Then in a separate PCR tube, we mixed 100 ng genomic DNA with 2.5 µL of 20 µM each of forward and reverse primer and 0.5 µL of FailSafe™ PCR Enzyme Mix (Epicentre, FS99250) and added nuclease-free water (Sigma, W4502) to make up the reaction volume to 25 µL. We amplified samples with cycling conditions, 80°C for 3 minutes, 94°C 3 minutes, 20 cycles of 94°C for 20 seconds, 64°C for 30 seconds, 68°C for 5 minutes, followed by 6 cycles of 94°C for 20 sec, 68°C for 5 minutes with 15 seconds extension in every cycle and a final extension at 68°C for 7 minutes. During the initial cycling conditions, we paused PCR machine after incubating samples at 80°C for 2 minutes. Then, while the tubes were still in the PCR machine, we immediately added 25 µl of pre-heated FailSafe PCR 2X PreMix D to the tube containing the template DNA mix. We mixed all the components with pipetting and resumed the PCR program. We resolved PCR products on 1 % agarose gel (Lonza, 50004) stained with ethidium bromide (Sigma, E1510) and imaged the gel using Bio-Rad ChemiDoc MP imaging system. Primer sequences used for PCR were, GAA_FP: 5’ GGCTTGAACTTCCCACACGTGTT 3’, GAA_RP: 5’ AGGACCATCATGGCCACACTT. We measured the distance between DNA bands moved in the ladder using ImageJ software. We generated a standard curve by plotting the logarithmic values of DNA band sizes against the distances they traveled. Next, we measured the distances that the DNA bands in our iPSC samples traveled and determined their sizes based on the standard curve.

##### *CUT&Tag*

We performed CUT&Tag as previously described on frozen cells (Kaya-Okur et al., 2020; Kaya-Okur et al., 2019). To harvest cells, we aspirated culture media and washed cells with 1XPBS (Corning, 21-040-CV). We added Accutase (Thermo Fisher Scientific, A1110501) to detach cells and incubated culture plates at 37°C for 3-5 minutes. We added equal volume of culture media and transferred the cell suspension into a tube. We counted cells using Countess 3 Automated Cell Counter and pelleted cells by centrifuging at 300 xg for 3 minutes at room temperature. We resuspended cells in a freezing media containing mTESRPlus media (STEMCELL Technologies, 100-0276) with 10% DMSO. We transferred cell suspension with $1x10^6$ hiPSCs into each cryovial and subjected to slow freeze using Mr. Frosty Freezing Container. We stored cryovials at -80°C for down-stream CUT&Tag experiments. Briefly, we activated Concanavalin A beads (Polysciences, 86057-3) by washing twice with Bead Activation Buffer (20 mM HEPES-KOH pH 7.5 (Thermo Fisher Scientific, J60712-AK), 10 mM KCl (Thermo Fisher Scientific, AM9640G),

1 mM $CaCl_2$ (Thermo Fisher Scientific, J63122-AD), 1 mM $MnCl_2$ (Thermo Fisher Scientific, J63150-AD)) before resuspending in Bead Activation Buffer. After activating the beads, we placed them on ice until the cells were washed. We quick-thawed $2x10^5$ iPSCs in a 37°C water bath and washed cell pellets thrice in Wash Buffer (20 mM HEPES-KOH pH 7.5, 150 mM NaCl (Invitrogen, AM9760G), 0.5 mM Spermidine (Sigma-Aldrich, S2501-5G), 1X Protease Inhibitor Cocktail (Roche, 11873580001)) before resuspending in Wash Buffer. We mixed activated Concanavalin A beads and cells and incubated the mixture for 10 minutes at room temperature (20-25°C) on a nutator to bind cells to beads. We removed the supernatant and resuspended the bead bound cells in 100 μL antibody buffer (Wash buffer with 0.1 % Digitonin (Sigma-Aldrich, 300410-1GM) and 2 mM EDTA (Invitrogen, 15575020)). Then we added IgG (Sigma-Aldrich, I8140) at a dilution ratio of 1:100 or Anti-DNA-RNA Hybrid Antibody, clone S9.6 (Millipore, MABE1095) at a dilution ratio of 1:50 and incubated overnight with gentle agitation at 4°C.

After overnight incubation, we washed samples twice with Digi-Wash Buffer (Wash Buffer with 0.1 % Digitonin) before resuspending in 100 μL Digi-Wash Buffer with 1:100 anti-rabbit IgG from guinea pig serum (Antibodies-online, ABIN101961) or 1:50 Anti-Mouse IgG (whole molecule) antibody produced in rabbit (Sigma-Aldrich, M7023). We mixed the solution thoroughly and incubated at room temperature for an additional hour. We washed cells twice in Digi-Wash Buffer and resuspended cells in 50 μL Digi-Wash Buffer with 2.5 μL of CUTANA pAG-Tn5 (EpiCypher, 15-1117). We incubated cells for 1 hour at room temperature to allow for pAG-Tn5 to tether to antibodies. Then we washed the samples thrice in 300-Digi-Wash Buffer (Digi-Wash Buffer with NaCl increased from 150 mM to 300 mM). We resuspended samples in 50 μL Tagmentation Buffer (300-Digi-Wash Buffer with 10 mM $MgCl_2$) and incubated them at 37°C for 1 hour to tagment chromatin. We stopped the reaction by adding 2.5 μL of 0.5 M EDTA and 22.5 μL 3X STOP buffer (0.504 mg/mL Proteinase K (New England Biolabs, P8107S), 0.6 % SDS (Thermo Fisher Scientific, 15553027), 300-Digi-Wash Buffer). We vortexed the sample to thoroughly mix and then incubated at 55°C for 2 hours to strip chromatin of Tn5 and release chromatin fragments. We extracted DNA from the supernatant using CleanNGS DNA & RNA Clean-Up Magnetic Beads (Bulldog Bio, CNGS500), according to the manufacturer’s protocol.

We performed library preparation by mixing 21 μL of sample, 25 μL NEBNext High-Fidelity 2X PCR Master Mix (New England Biolabs, M0541S) with 2 μL of custom i5 nextera index primers and 2 μL of custom i7 nextera index primers (Buenrostro et al., 2015). We ran the following PCR program for proper indexing and gap filling: 58°C for 5 mins, 72°C for 5 mins, 98°C for 30 sec, (98°C for 10 sec, 63°C for 10 sec) - 7-12 cycles, 72°C for 1 min, and then the reactions were held at 4°C. We performed dual-sided size-selection of adaptor-ligated libraries using CleanNGS DNA & RNA Clean-Up Magnetic Beads, selecting for fragments above 200 and under 1 kb, according to the manufacturer’s protocol.

##### *Total RNA-seq*

We used 1 million cells to isolate RNA for total RNA-seq. To harvest hiPSC, we removed culture media and washed cells with 1XPBS (Corning, 21-040-CV). We added Accutase (Thermo Fisher Scientific, A1110501) to detach cells and incubated culture plates at 37°C for 3-5 minutes. We added equal volume of 1XPBS and transferred the cell suspension into a tube. We counted cells using Countess 3 Automated Cell Counter and collected cells by centrifuging at 300 xg for 3 minutes at room temperature. We resuspended cells in 1XPBS and aliquoted 1 million cells into each tube. We collected cells by centrifuging tubes at 300 xg for 5 minutes at 4°C. We aspirated 1XPBS and flash froze tubes in liquid nitrogen and stored cell pellets -80°C. We isolated total RNA using mirVana miRNA Isolation Kit (Invitrogen, AM1560) according to the manufacturer’s instructions. To remove residual genomic DNA, we treated RNA samples with rDNase I (Ambion, AM1906) according to the manufacturer’s protocol. To assess the integrity of RNA, we used Agilent Bioanalyzer RNA 6000 Pico kit (Agilent, 5067-1513) and confirmed that all RNA samples had RNA integrity number (RIN) >9. We prepared RNA-seq libraries using NEBNext Ultra II RNA Library Prep Kit for Illumina (NEB, E7770S) according to the manufacturer’s instructions. Briefly, we used 100 ng of DNase-treated total RNA as input and depleted rRNA from RNA samples using NEBNext rRNA Depletion Kit v2 (NEB, E7400). We performed RNA fragmentation and priming at 94°C for 8 minutes to yield insert size ~200 bp. Then we performed first strand and second strand cDNA synthesis and purified double stranded cDNA using 1.8X NEBNext Sample Purification Beads to remove primers. We used purified cDNA to perform end repair and adaptor ligation. Finally, we PCR amplified adapter ligated cDNA with 10 cycles and purified samples using 0.9X NEBNext Sample Purification Beads to remove primers. We assessed RNA-seq library size and quality using the Agilent Bioanalyzer High Sensitivity DNA kit (Agilent, 5067-4626). We quantified library concentration using the Qubit DNA high-sensitivity kit (Invitrogen, Q32851) and the Kapa Library Quantification Kit (KAPA Biosystems, KK4835).

##### ***Cell fixation for Hi-C***

We fixed all hiPSCs for Hi-C as described previously (Beagan *et al.*, 2017; Beagan *et al.*, 2016; Beagan *et al.*, 2020; Calderon *et al.*, 2022b; Chandrashekar *et al.*, 2024; Emerson *et al.*, 2022a; Hsu *et al.*, 2017; Kim *et al.*, 2019; Kim *et al.*, 2018; Malachowski *et al.*, 2023; Phillips-Cremins *et al.*, 2013; Sun *et al.*, 2018; Titus *et al.*, 2024; Zhang *et al.*, 2020; Zhang *et al.*, 2019). We replaced culture media with DMEM/F-12 (Gibco, 11320033) basal media and added fresh 11% formaldehyde fixation solution (50 mM HEPES-KOH (pH 7.5) (Boston BioProducts, BBH-75-K), 100 mM NaCl (Invitrogen, AM9760G), 1 mM EDTA (Invitrogen, 15575020), 0.5 mM EGTA (Bioworld, 40520008-1), and 11% formaldehyde (Sigma, F8775)) to a final concentration of 1% (v/v) formaldehyde. We incubated plates for 10 minutes at room temperature with gentle swirling every 2 minutes. To quench fixation reaction, we added glycine (Sigma-Aldrich, 50046) to a final concertation of 125 mM and incubated for 5 minutes at room temperature followed by 15 minutes at 4°C. We gently harvested fixed hiPSCs from the dish by using a cell scraper (Corning, 353089) and pelleted them by centrifuging at 1,350 xg for 5 minutes at 4°C. Finally, we washed fixed cells in cold 1X PBS, flash frozen in liquid nitrogen, and stored cell pellets at -80°C for downstream experiments.

##### ***In situ Hi-C***

In situ Hi-C was carried out as previously described with some modifications (Rao et al., 2014; Zhang *et al.*, 2019). Briefly, we lysed 2 million cells in 250 μL of ice-cold Hi-C lysis buffer (10 mM Tris-HCl pH 8.0 (Invitrogen, 15568025), 10 mM NaCl (Invitrogen, AM9760G), 0.2 % Igepal CA630 (Sigma-Aldrich, I8896), 1X Protease Inhibitors Cocktail, (Roche, 11873580001)) by incubating on ice for 30 min with intermittent mixing. We washed nuclei with 500 μL of ice-cold cell lysis buffer and centrifuged at 2,500 xg at 4°C. We permeabilized nuclei by adding 50 μL of 20 % SDS (Fisher Scientific, BP1311) and incubated samples at 62°C for 10 minutes. We quenched SDS with 145 μL of molecular biology-grade water and 25 μL of 10 % Triton X-100 (Sigma-Aldrich, 93443) and incubated at 37°C for 15 minutes. We digested the chromatin by adding 25 μL of 10X NEBuffer 3.1 (New England Biolabs, B6003) and 100 U of DpnII enzyme (New England Biolabs, R0543) and incubated at 37°C for overnight with shaking. To inactivate DpnII, we incubated the reaction mixture at 65°C for 20 min and then cooled to the room temperature. To fill in the DpnII digested fragment overhangs and mark the DNA ends with biotin, we added 50 μL of fill-in master mix containing 37.5 μL of 0.4 mM biotin-14-dATP (Invitrogen, 19524-016), 1.5 μL of 10 mM dCTP, 1.5 μL of 10 mM dGTP, 1.5 μL of 10 mM dTTP, and 8 μL of 5 U/μl DNA Polymerase I, Large (Klenow) Fragment (New England Biolabs, M0210) to each reaction tube and incubated at 37°C for 45 minutes with rotation. Then, we performed proximity ligation by adding 900 μL of ligation master mix (669 μL molecular biology-grade water, 120 μL 10X NEB T4 DNA ligase buffer (NEB, B0202), 100 μl 10 % Triton X-100 (Sigma-Aldrich, 93443), 6 μl 20 mg/mL Bovine Serum Albumin, 5 μl 400 U/μl T4 DNA Ligase (NEB, M0202)) and incubated at room temperature for 4 hours with slow rotation. To reverse cross-link chromatin, we pelleted nuclei and resuspend pellet in 300 μl of 10 mM Tris-HCl, pH 8 (Invitrogen, 15568025), 0.5 M NaCl (Invitrogen, AM9760G), 1 % SDS solution (Fisher Scientific, BP1311-200) and 50 μL of 20 mg/ml Proteinase K (New England Biolabs, P8107S) and incubated at 55°C for 30 minutes followed by 68°C overnight. We purified DNA by ethanol precipitation and resuspended pellet in 1X Tris buffer (10 mM Tris-HCl, pH 8).

We sheared DNA to an average size of 400 bp using Covaris S220 sonicator with 140 W peak incident power, 10 % duty factor, and 200 cycles per burst for 55 seconds. We further size-selected 200-600 bp DNA fragments using AgenCourt Ampure XP beads (Beckman Coulter, A63881) according to the manufacturer’s protocol. To prepare for biotin pull-down, we washed 150 μL of 10 mg/mL Dynabeads MyOne Streptavidin T1 beads (Invitrogen, 65602) with 400 μL of 1X Tween Washing Buffer (1X TWB: 5 mM Tris-HCl pH 7.5 (Invitrogen, 15567027), 0.5 mM EDTA (Invitrogen, 15575020), 1 M NaCl (Invitrogen, AM9760G), 0.05 % Tween 20 (Sigma-Aldrich, P9416)). We resuspended beads in 300 μL of 2X Binding Buffer (2X BB: 10 mM Tris-HCl pH 7.5 (Invitrogen, 15567027), 1 mM EDTA (Invitrogen, 15575020), 2 M NaCl (Invitrogen, AM9760G)) and added the beads to the reaction tube containing 300 μL of sheared DNA. Then to bind biotinylated DNA to the streptavidin beads, we incubated reaction tube at room temperature for 15 minutes with rotation. We washed beads twice by adding 600 μL of 1X TWB and incubated on a Thermomixer at 55°C for 2 minutes with mixing, washed once with Elution buffer (Qiagen, 19086), and resuspended in 50 μl of Elution Buffer. We prepared Hi-C libraries using the NEBNext Ultra II DNA Library Prep Kit for Illumina (NEB, E7645S) according to the manufacturer’s protocol. During library preparation, before PCR amplification, we eluted DNA in Elution buffer from streptavidin beads by boiling at 98°C for 10 minutes. We assessed the quality and size distribution of libraries using Agilent Bioanalyzer High Sensitivity DNA Analysis Kit

(Agilent, 5067-4626). We quantified library concentration using the Qubit DNA high-sensitivity kit (Invitrogen, Q32851) and the Kapa Library Quantification Kit (KAPA Biosystems, KK4835) before sequencing on either Illumina NextSeq500 or NovaSeq 6000.

##### *Illumina sequencing*

We sequenced all libraries on an Illumina NextSeq 1000 or NovaSeq 6000 unless specified otherwise. Prior to sequencing, we analyzed library quality and size distribution with Agilent Bioanalyzer High Sensitivity DNA Analysis Kits (Agilent, 5067-4626). We quantified library concentration using the Qubit high sensitivity DNA assay kit (Invitrogen, Q32852) and the Kapa Library Quantification Kit (KAPA Biosystems, KK4835). We sequenced Hi-C libraries with 37 bp paired-end reads (75 cycles), CUT&Tag libraries with 50 bp paired-end reads (100 cycles) and RNA-seq libraries with 75 bp paired-end reads (150 cycles). The total number of reads sequenced for all datasets generated in this study are listed in **Table S2.**

#### QUANTIFICATION AND STATISTICAL ANALYSIS

##### *CUT&Tag data processing*

We concatenated reads from all lanes for each sample. We soft trimmed consecutive bases with poor quality scores (<Q20), removed adapters, and discarded reads with less than 15 bases using cutadapt (v4.9). We mapped CUT&Tag sequencing data using Bowtie2 (v2.4.1) with parameters “--local --very-sensitive-local --no-mixed --no-discordant --phred33 -I 10 -X 700”. We removed duplicates and unmapped reads and then converted the file to bam format using Samtools (v1.21) fixmate, sort, markdup “-r”, and view “-F 4” commands. We also filtered out reads mapping to chrM with samtools view “-e ‘rname!=”chrM”’” We downsampled mapped reads for all samples to the lowest number of mapped reads for CUT&Tag using Samtools view with parameters “-hbs” and a seed of 42. Indices were created for each file using Samtools “index”. IgG negative controls from NL_1 and ML-Del_2 did not pass QCs for sequencing. We used the negative control from NL_2 or ML-Del_1 when input comparisons were required. We used BamCoverage from deeptools (v3.5.5) using the “--extendReads --binSize 10 --smoothLength 30” parameters to create bigwigs. We normalized our samples by min-max scaling each sample relative to each chromosome. We called R-loop peaks using MACS2 (v2.2.9.1) bdgbroadpeak with a strict cut off at the $99^{th}$, $97.5^{th}$, or $95^{th}$ percentile and a relaxed cutoff at the $97.5^{th}$, $95^{th}$, or $90^{th}$ percentiles. We

used a minimum length of 200, max level one gap of 200, and max level 2 gap of 1000. We selected the cutoffs after analyzing the output of the cutoff analysis for all samples.

##### ***R-loop peak analysis***

We generated reproducible peak calls by intersecting calls at each threshold between genotypic replicates. To generate genotype specific peak calls, we performed exclusive intersections between reproducible calls to create NL unique, ML unique, ML-Del unique, and invariant peak calls. We plotted venn diagrams using custom python code. We performed genomic feature enrichment analysis by creating nine mutually exclusive groupings from the gencode v49 gtf: CpG-Island Promoter, Non-CpG Promoter, Non-Promoter CpG Island, 5' UTR, 3' UTR, Exon, TES, Intron, and Intergenic. We defined promoters as -3kb/+1kb from the TSS of a gene. We split promoters based on their localization with CpG-Islands using UCSC CpG-Island annotation. We calculated log2(Obs/Exp) and calculated the statistical significance using a one-sided binomial test followed by Benjamini-Hochberg FDR correction. We performed gene ontology analysis using WebGestaltPy and “geneontology_Biological_Process_noRedundant”. Our target set was isolated by extracting NL unique, ML unique, ML-Del unique, or invariant peaks associated with a protein coding or lncRNA promoter. We established a background set by extracting all promoters that did not intersect with any R-loop peaks across our 4 classifications. We plotted the enrichment ratio of the top overlapping biological processes after applying multiple testing correction (Benjamini-Hochberg, FDR $< 0.05$) for our Over Representation Analysis. We used deeptools (v3.5.5) computeMatrix for large scale calculations across samples, such as in Figure 2B.

##### ***R-loop correlation with gene expression***

We characterized the relationship between R-loops and gene expression by comparing TPM-normalized RNA-seq bigwig signal with R-loop signal across promoters and gene bodies genome-wide. We plotted the average coverage across each gene body or promoter (bin size 1, no flanks). Promoters were defined as the window spanning 3kb upstream of the TSS to 1kb downstream of the TSS. We limited promoters to only those that were annotated as protein_coding or lncRNA in the gencode v49 annotation gtf. We determined the relationship between RNA-seq signal and R-loop signal at each window using Spearman correlation coefficient. We used a pseudo count of 1 to avoid division by zero when calculating log fold changes.

To compare RNA expression and R-loop signal across conditions rather than samples, we averaged R-loop bigwig signal within genotypes to produce values that could be compared against DESEQ2’s fold change calculations between genotypes. R-loop peaks were assigned to genes based on our promoter definition of 3kb upstream and 1kb downstream of the TSS. In cases where a single R-loop peak was assigned to more than one gene, we assigned the peak to the gene with the closest TSS. If an R-loop peak did not localize with a promoter, it was assigned to the gene with the closest TSS within 50kb. If not TSS was proximal within 50kb, the peak was dropped.

To calculate DEG expression relative to differential R-loop peaks, we assigned R-loop peaks to genes as described above. We constructed 2x2 contingency tables where the first row was a condition-specific set of R-loop peaks and the first column was either upregulated or downregulated genes in a condition. For example, we compared NL unique, ML unique, and ML-Del unique R-loop peaks across genes that were upregulated or downregulated in ML samples or upregulated or downregulated in ML-Del samples. Our second row consisted of invariant peaks while our second column contained genes with a log2 fold change between -1 and 1, representing unchanged expression, to create a disjoint null set. We calculated odds ratios and performed a two-tailed Fisher’s exact test to determine the effect size and statistical significance of our observations. We performed Benjamini-Hochberg multiple testing corrections and set our FDR $< 0.05$.

##### ***Gene expression stratification***

We stratified our RNA-seq or R-loop CUT&Tag bigwigs (see bigwig normalization in RNA-seq gene expression processing) into 5 quintiles based on the promoter signal. We plotted the R-loop or RNA-seq signal against each stratum. We used a pseudo count of 1 to avoid division by zero when calculating log2 fold changes.

##### ***RNA-seq gene expression processing***

We concatenated reads from all lanes for each sample. We soft trimmed consecutive bases with poor quality scores (<Q20), removed adapters, and discarded reads with less than 40 bases using cutadapt. We mapped RNA-seq reads to gencode v49 for both cDNA and ncRNA using kallisto (v 0.52.0) quant with 100 bootstraps of transcript quantification as described in the kallisto documentation (Bray et al., 2016). We converted the resulting quantifications into DESEQ2 format and mapped transcript level counts to gene level counts in R using the package “tximport”

(v1.30.0) according to DESEQ2 documentation (Love et al., 2014). We filtered out genes with mean counts less than 10 across all samples from analysis and normalized data using the DESEQ2 median of ratios. We determined differentially called genes across conditions (ML, NL, Del) studied in a pairwise manner using DESEQ2 (v1.42.0) LRT. Genes were considered differentially expressed if the log2 fold change magnitude was $> 0$ and an adjusted p-value $< 0.1$. While generating a count matrix with kallisto, we used the “--genomebam” parameter to generate pseudoalignments and pseudobam files. We used Deeptools with the “--smoothLength 30 --binSize 10 --normalizeUsing CPM” parameters to generate normalized bam files.

##### ***Hi-C data analysis***

We processed Hi-C data as previously described (Beagan *et al.*, 2020; Chandrashekar *et al.*, 2024; Emerson *et al.*, 2022a; Malachowski *et al.*, 2023; Titus *et al.*, 2024; Zhang *et al.*, 2020; Zhang *et al.*, 2019). Briefly, we processed Hi-C reads using Hi-C Pro (version 2.7.7). We aligned paired-end reads independently to the hg38 human genome using Bowtie2 (v2.2.9) (global parameters: --very-sensitive –L 30 –score-min L,-0.6,-0.2 –end-to-end --reorder; local parameters: --very-sensitive –L 20 –score-min L,-0.6,-0.2 –end-to-end --reorder). We then filtered out unmapped reads, non-uniquely mapped reads, and PCR duplicates and paired the remaining uniquely aligned reads. We assembled raw cis contact matrices for all samples into 20kb non-overlapping bins, merged replicates, filtered for poorly mapped regions, and balanced using the Knight-Ruiz algorithm. We normalized the balanced cis matrices across all iPSCs lines using simple scaling factors to normalize for sequencing depth (Fernandez *et al.*, 2020; Zhang *et al.*, 2019).

##### ***Hi-C log2 comparison***

To directly compare Hi-C contact matrices between two iPSC lines, log2 difference heatmaps were created by taking the log2 ratio of the two contact matrices for the region of interest. Any values in either contact matrix that were less than 10 were dropped before normalizing. We examined the *FXN* locus with a 700 kb radius around the gene.

##### ***Quality checks***

Quality checks were performed on the raw reads, alignments, and output gene counts using FastQC (v0.12.1), MultiQC (v1.25.1), and custom python scripts which have been deposited on Zenodo when applicable.
